# Impact of Sex on Oxycodone Intravenous Self-Administration in Wistar Rats

**DOI:** 10.64898/2026.12.28.777192

**Authors:** Michael A. Taffe, Yanabel Grant

## Abstract

**Background:** Reports of sex differences in the intravenous self-administration (IVSA) of opioid drugs has varied, with some studies showing no difference and other studies showing female rats IVSA at higher rates. Methodological differences (opioid identity, rat strain, session duration) make it difficult to generalize.

**Objective:** To determine if IVSA of oxycodone differs between male and female young adult Wistar rats when trained in 8 h sessions.

**Methods:** Female (N=8) and male (N=7) Wistar rats were first compared on the anti-nociceptive and hyperthermic effects of oxycodone (0-5 mg/kg, s.c.) and thereafter initiated on intravenous self-administration (IVSA) of oxycodone in 8 h sessions on a fixed-ratio 1 (FR1) schedule of reinforcement. Dose substitutions of oxycodone (0, 0.015, 0.06, 0.3 mg/kg/infusion) or heroin (0, 0.0075, 0.03, 0.12 mg/kg/infusion) were examined under FR1 in a counterbalanced order in 2 h sessions. The IVSA of the highest per-infusion doses of oxycodone and heroin were then contrasted under a Progressive Ratio schedule of reinforcement.

**Results:** Anti-nociceptive effects were blunted in females compared with males and hyperthermia was observed in males only. The sexes did not differ during acquisition of oxycodone IVSA, however females self-administered more oxycodone or heroin infusions during FR1 dose-substitution testing and obtained more reinforcers in the PR test.

**Discussion:** While female rats are less sensitive to anti-nociceptive and hyperthermic effects of oxycodone, males and females acquire oxycodone IVSA in 8 h sessions equivalently. The dose substitution tests show that inferred sex differences in opioid IVSA likely depend on the training or probe doses selected.

## Introduction

Despite a growing interest in examining sex as a biological variable (Clayton and Collins, 2014; Shansky and Woolley, 2016) in laboratory rodent drug self-administration studies, as reviewed (Anker and Carroll, 2011; Flores et al., 2019; Lynch, 2018; Martinez-Caballero et al., 2025), there is yet to be a clear consensus even for relatively well studied drug classes such as the opioids. Although the first studyof rat intravenous self-administration (IVSA) of morphine was conducted in female rats (Weeks, 1962), a large body of subsequent work focused mainly on male rats. Where the sexes have been contrasted, some reports found no sex-difference in the IVSA of heroin, oxycodone or fentanyl (Blount et al., 2026; Carter et al., 2021; D’Ottavio et al., 2023; Dick et al., 2026; Lynch and Carroll, 1999; Mavrikaki et al., 2021; Mavrikaki et al., 2017; Rakowski et al., 2025; Richardson et al., 2026) and others found that females IVSA at higher rates (Cicero et al., 2003; Deckers et al., 2025; Klein et al., 1997; Nguyen et al., 2020; Taffe, M. A. et al., 2026b). Due to differences in the opioid identity, methodological variation in training dose, daily session length, prior operant training, rat strain and other factors it can be difficult to generalize a conclusion about sex differences in IVSA or predict outcomes in a given model.

A number of our recent studies of rats trained on heroin IVSA in 2 h (short) access conditions show that female rats IVSA more infusions on a mg/kg basis. This included studies in young adult heterogenous stock rats (Taffe, M. A. et al., 2026b) as well as in young and middle aged Wistar rats (Taffe, M. A. et al., 2026a). We also found previously that female Wistar rats self-administered more infusions of oxycodone (0.15 mg/kg/infusion) in 8 h sessions than did male rats during acquisition and in a fixed-ratio (FR) dose-substitution procedure (Nguyen et al., 2020). However, in that study animals had been exposed to vapor inhalation of THC or vehicle as adolescents before starting IVSA training as young adults. In another study, male and female Wistar rats self-administered oxycodone in *six* hour sessions at roughly similar rates during acquisition (Nguyen et al., 2024), although in this study half of each cohort was exposed to Δ^9^-tetrahydrocannabinol prior to each IVSA session. It is therefore possible that the duration of access during training is critical to establishing a sex difference.

The goal of the present investigation was to further determine if the propensity to self-administer oxycodone under 8 h acquisition conditions varies by sex in Wistar rats in the young adult age range. The focus was on the acquisition of IVSA of oxycodone and post-acquisition dose-substitution of oxycodone and heroin. Oxycodone-induced nociception (using a warm water tail-withdrawal assay) and temperature disruption was assessed prior to IVSA to determine any sex differences in the involuntary behavioral effects of oxycodone in these groups, as prior studies suggest females are less sensitive to morphine-induced analgesia, more sensitive to oxycodone analgesia and equivalently sensitive to methadone analgesia (Holtman and Wala, 2006, 2007; Mogil et al., 2000).

## Methods

### Subjects

Male and Female Wistar (N=8 per group; CRL) were received at 12 weeks of age. The vivarium was kept on a 12:12 hour reversed light-dark cycle (lights out at 0800); studies were conducted during vivarium dark. Food and water were provided ad libitum in the home cage and in the operant chambers. One male was euthanized after developing an abdominal mass at 15 weeks of age, thus N-7 for the experiments. Procedures were conducted in accordance with protocols approved by the IACUC of the University of California, San Diego and were consistent with recommendations in the NIH Guide (Garber et al., 2011).

### Drugs

Heroin (Diamorphine HCl), and oxycodone HCl were dissolved in physiological saline for injection. Heroin was provided by NIDA Drug Supply and oxycodone was obtained from Spectrum Chemical MFG Corp (Gardena, CA).

### Nociception and Body Temperature

Tail withdrawal latencies (from ∼2 cm insertion in a 52°C water bath) and rectal temperature were assessed prior to injection and 30 and 60 minutes post-injection, as previously described (Gutierrez et al., 2022b; Nguyen et al., 2018). The impact of doses of oxycodone (0, 1.0, 3.2, 5.0 mg/kg, s.c.) were assessed with order counter-balanced. This was initiated first at 14 weeks of age (before IVSA) and repeated starting 29 (male) or 30 (female) weeks of age, i.e., at least 10 days after the final IVSA session. One female was evaluated starting 4 days after the final IVSA session due to a re-catheterization extending the IVSA timeline. One of the five males that completed the IVSA studies had an adverse reaction to the 5 mg/kg dose which could not be countered with naloxone. The animal was euthanized thus N=4 for the final study. A 3-4 day interval was imposed between evaluations for each dose series.

### Surgery and Catheter Maintenance

Rats were surgically prepared with chronic indwelling intravenous catheters at 18 (males) or 19 (females) weeks of age using gas anesthesia and sterile procedures, as previously described (Aarde et al., 2015; Nguyen et al., 2021; Taffe, M. A. et al., 2026b). Catheter patency was assessed with the administration of 6 mg/kg of the ultra-short-acting barbiturate anesthetic, Brevital sodium (1 % methohexital sodium; Eli Lilly, Indianapolis, IN), i.v.. One male was re-catheterized in the opposite vein in a second surgical procedure at 20-23 weeks of age. Three male rats developed non-viable port connecters during acquisition which were repaired. After recovery and/or repair rats were returned to the experimental sequence.

### IVSA Acquisition

Intravenous self-administration (IVSA) was initiated in eight-hour sessions with 0.15 mg/kg/infusion oxycodone available on a Fixed Ratio 1 schedule of reinforcement with sessions run weekdays starting at 22 (females) or 20 (males) weeks of age. A single priming infusion was administered if no responses were made in the initial 30 minutes of a session; these were not counted as reinforcers obtained. Across the acquisition interval for all rats, no primes were delivered on Sessions 6-7,10-14, one prime was delivered on Sessions 5, 8 and 9, two were delivered on Sessions 2-4 and four on the first Session. The males were run in six h sessions on sessions 4 and 5 due to unavoidable exigent circumstances. After acquisition, male rats were run in 4 hour sessions (sessions 16-27) and then 2 h session from Session 28 onward; with two re-catheterized animals restarted on Session 20 and two on 25 in 4 h sessions. Female rats were placed on 4 h sessions for Sessions 15-18 and on 2 h sessions from Session 19 onwards.

### Dose Substitution

#### Fixed Ratio

Rats were tested with different per infusion doses of oxycodone (0, 0.015, 0.06, 0.3 mg/kg/infusion) available on a FR1 schedule of reinforcement in a counterbalanced order in 2 h sessions. This was then repeated for doses of heroin (0, 0.0075, 0.03, 0.12 mg/kg/infusion). Four male rats were re-catheterized during acquisition and returned to the study prior to the oxycodone dose substitutions with the one animal that remained patent through acquisition. One male rat was suspended for several weeks after acquisition by protocol due self-injurious behavior and then returned to the study for the heroin dose-substitution, thus N=6 for the heroin study. One female rat’s catheter was non-patent during the oxycodone dose series and another during the heroin series. One female rat’s catheter was damaged enough to prevent connection during the heroin dose-substitution however it was repaired and the heroin FR series completed after the PR (see below).

#### Progressive Ratio

In the PR paradigm, the required response ratio was increased after each reinforcer delivery within a session (Hodos, 1961; Segal and Mandell, 1974) as determined by the following equation (rounded to the nearest integer): Response Ratio=5e^(injection number\**j*)–5 (Richardson and Roberts, 1996). In this study the *j* value was set to 0.2. Rats were tested with vehicle or with oxycodone (0.3 mg/kg/infusion) or heroin (0.12 mg/kg/infusion) in a counterbalanced order; sessions were terminated after 3 hours. One male rat’s catheter became untenable and one male rat was found dead of unknown causes prior to the PR study, thus N=4 for the male group.

### Data Analysis

Tail-withdrawal latencies, rectal temperatures, the number of infusions obtained, the percent of responses on the drug-associated lever, and total responses on the drug-associated lever (for the PR) were analyzed by 2-way ANOVA including within-subjects factors for acquisition Session, Dose condition, time Bin within the session or Time of Assessment (Pre/Post IVSA), as well as a between-groups factor for Sex, as relevant. Analysis of the infusions obtained in the initial 2 h of each session and in the initial 5 minutes of each session was included to enhance comparison with short-access and loading phase phenomena in prior or subsequent investigations. Percent responses on the drug-associated lever were undefined, and thus treated as missing values, when no responses on either lever were made. The final completed ratio in the PR procedure was defined as the breakpoint. Mixed effects analysis was used in any cases where data points were missing for a given subject. In all analyses, a criterion of P<0.05 was used to infer a significant difference. Significant main effects were followed with post-hoc analysis using Tukey (multi-level factors), Sidak (two-level factors) or Dunnett (treatments versus control within group) correction. All analysis used Prism for Windows (v. 11.2.0; GraphPad Software, Inc, San Diego CA).

## Results

### Nociception and temperature

When assessed prior to IVSA, oxycodone injection decreased nociception and increased body temperature and the ANOVAs confirmed that withdrawal latencies [Sex: F (1, 29) = 27.29; P<0.0001, Dose: F (1.688, 48.96) = 54.22; P<0.0001, Interaction: n.s.] and body temperatures [Sex: F (1, 29) = 103.7; P<0.0001, Dose: F (2.939, 85.24) = 19.21; P<0.0001, Interaction: F (2.939, 85.24) = 3.66; P<0.05] were significantly altered 30 minutes after injection (**Figure 1**). The Tukey post-hoc test of tail withdrawal latencies limited to all orthogonal comparisons confirmed significant differences between vehicle and the 0.32 and 5.0 mg/kg doses within both male and female groups, a difference between the 1.0 and 3.2 mg/kg doses for the female group and a difference between the 1.0 and 5.0 doses for the male group. The Tukey post-hoc test of body temperature limited to all orthogonal comparisons confirmed body temperatures differed between the sexes at each dose and were elevated in the male group after each oxycodone dose compared with vehicle injection.

**Figure 1.**
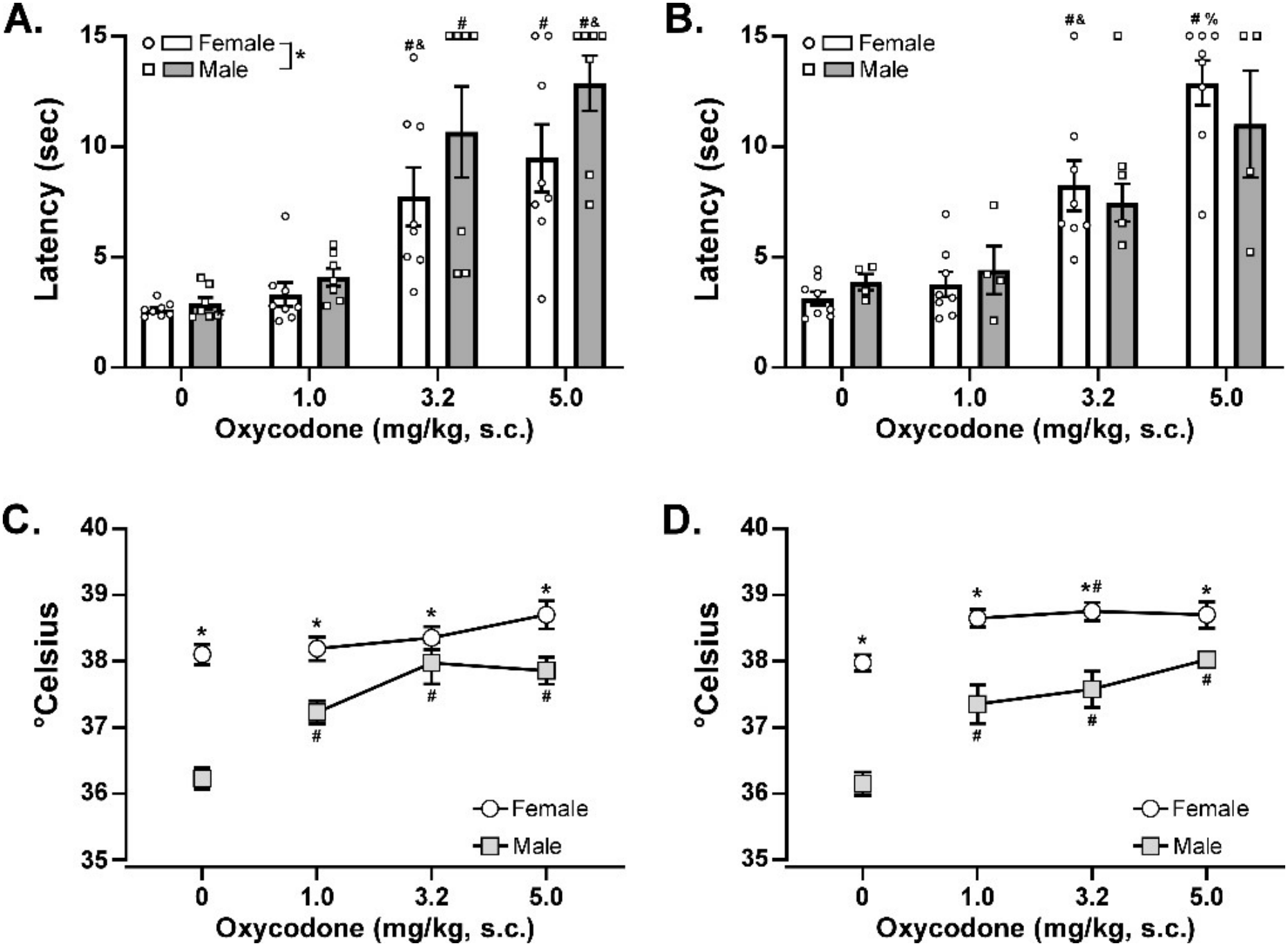
A, B) Mean (female N=8, male N=4-7; ±SEM) and individual tail-withdrawal latency and C,D) mean (±SEM) rectal temperatures observed 30 minutes after injection before (A,C) and after (B, D) intravenous self-administration (IVSA). A significant difference between sexes is indicated with *. Within group, a significant difference from the vehicle is indicated with #, from the 1.0 mg/kg condition with & and from the 3.2 mg/kg condition with %.

When assessed after completion of IVSA studies, oxycodone injection again decreased nociception and increased body temperature. The ANOVAs confirmed significant effects on withdrawal latencies [Sex: n.s., Dose: F (2.050, 20.50) = 24.22; P<0.0001, Interaction: n.s.] and body temperatures [Sex: F (1, 10) = 73.38; P<0.0001, Dose: F (2.672, 26.72) = 20.55; P<0.0001, Interaction: F (2.672, 26.72) = 3.46; P<0.05]. The Tukey post-hoc test of the marginal means of tail withdrawal latencies confirmed significant differences between all dose pairs except saline versus 1.0 mg/kg; this pattern was also confirmed within the female group. The Tukey post-hoc test of body temperature limited to all orthogonal comparisons confirmed body temperatures differed between the sexes at each dose, were elevated in the female group after the 3.2 mg/kg dose compared with vehicle injection and were elevated in the male group after each oxycodone dose compared with vehicle injection.

Statistical analysis of the tail withdrawal latencies and body temperature responses within each sex did not confirm any significant differences associated with the time of assessment.

### IVSA Acquisition

Analysis of the acquisition was done with mixed-effects models because of drop out of three males (after 3 [excluded], 9 and 11 sessions) of the original seven animals due to damaged catheter ports. No differences in the number of reinforcers were confirmed across sex, and each sex gradually increased intake over the first session (**Figure 2**). The mixed-effects analysis confirmed that the number of oxycodone infusions obtained during acquisition (**Figure 2 A**) varied by Session [F (4.471, 50.91) = 8.87; P<0.0001] but not by Sex [F (1, 12) = 0.30; n.s.] or the Interaction [F (4.471, 50.91) = 0.90; n.s.]. Of the male rats, six completed to session 9 with functional catheters, five to Session 11 and four to Session 14. All eight female rats completed the experiment to Session 14. The Dunnett post-hoc test of the marginal means further confirmed a significant difference between the first session and Sessions 6, 8-14, across sex.

**Figure 2.**
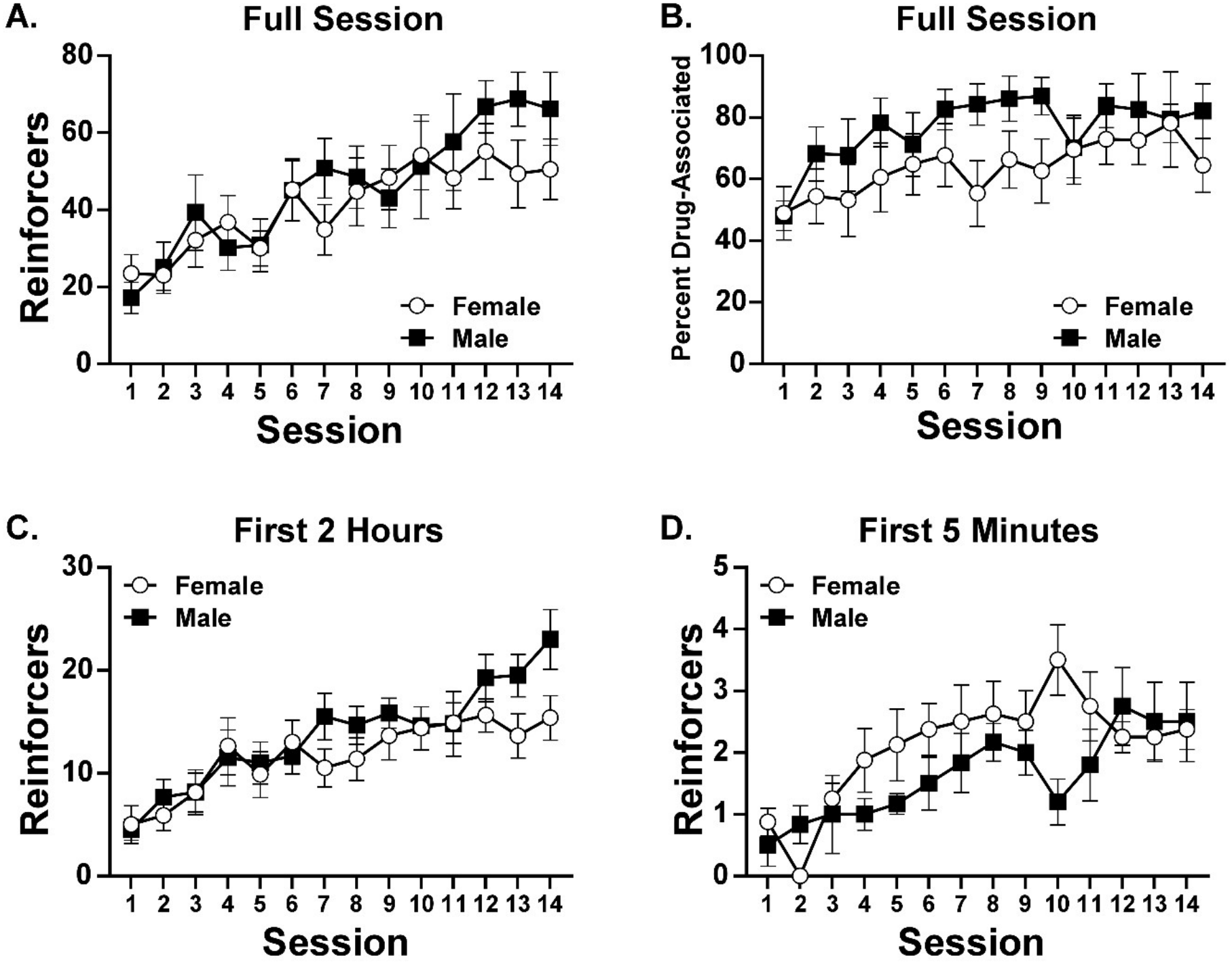
Mean (±SEM) A) infusions of oxycodone (0.15 mg/kg/infusion) obtained and B) the percentage of responses on the drug-associated lever in 8 h sessions by adult male (N=4-6) and female (N=8) Wistar rats during acquisition. Mean (±SEM) infusions obtained in C) the first 2 hours and D) the first five minutes of each session. There were no significant differences confirmed between groups for any measure.

The percentage of responses directed at the drug associated lever (**Figure 2 B**) also differed by Session [F (3.471, 39.51) = 3.06; P<0.05] but not by Sex [F (1, 12) = 1.68; n.s.] or the Interaction [F (3.471, 39.51) = 0.82; n.s.]. The Dunnett post-hoc test of the marginal means further confirmed a significant difference between the first session and Sessions 6, 8,9,11-14.

Analysis of the infusions obtained in the initial subset of each session (**Figure 2 C, D**) confirmed a similar outcome, i.e., a significant differences in infusions earned in the *first 2 h* [Session: F (4.435, 50.49) = 10.35; P<0.0001, Sex: F (1, 12) = 1.22; *n*.*s*., Interaction [F (4.435, 50.49) = 1.092; *n*.*s*.] as well as in the *first 5 minutes* [Session: F (5.287, 60.19) = 5.75; P<0.0005, Sex: F (1, 12) = 2.08; *n*.*s*., Interaction [F (5.287, 60.19) = 1.74; *n*.*s*.]. The Dunnett post-hoc tests of the marginal means confirmed significantly more infusions were obtained in both the first 2 h and the first five minutes of Sessions 6-14 compared with the first session.

### Fixed Ratio Dose Substitution

Rats self-administered different numbers of infusions depending on dosing condition, and female rats self-administered more infusions than males, in both the oxycodone and heroin substitutions (**Figure 4**). The ANOVA confirmed significant effects of Sex [F (1, 10) = 5.33; P<0.05] and Dose: [F (1.281, 12.81) = 17.68; P<0.001], but not the Interaction on *oxycodone* infusions obtained. The Tukey post-hoc test of the marginal means for dose confirmed significant differences between all dosing conditions save that 0.06 did not differ from vehicle. The Tukey test limited to all orthogonal comparisons confirmed the same dose pattern within the female group and significant differences between the sexes for the vehicle condition.

**Figure 4.**
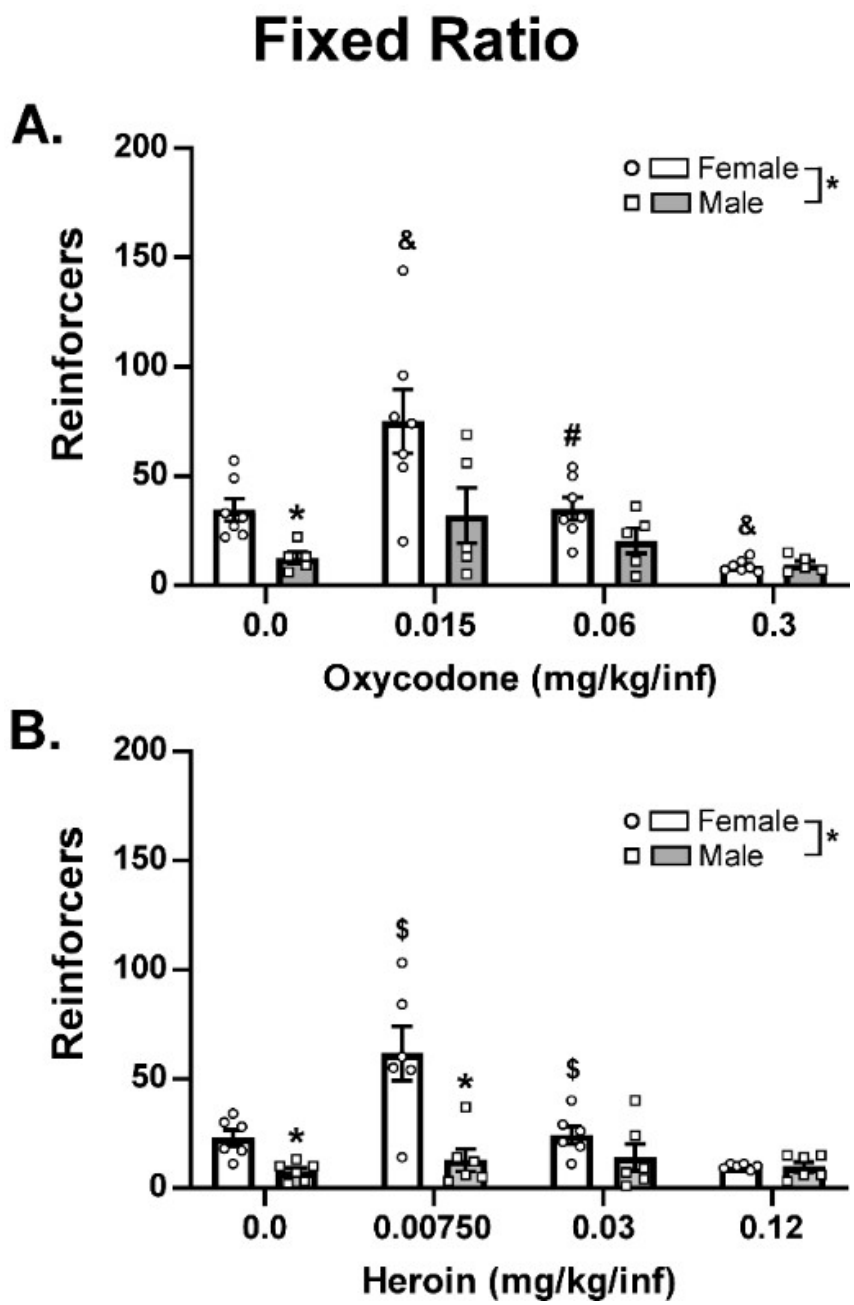
Mean (±SEM) and individual infusions of A) oxycodone and B) heron obtained in a dose-substitution procedure under a FR1 contingency by female (N=6-7) and male (N=6-8) Wistar rats. A significant difference between sexes is indicated with *. A significant difference from all other dosing conditions within group with &, from all other conditions except vehicle with #, and from the 0.12 mg/kg dose with $.

The ANOVA confirmed significant effects of Sex [F (1, 10) = 11.73; P<0.01] and Dose: [F (1.608, 16.08) = 12.45; P=0.001], and of the Interaction [F (1.608, 16.08) = 9.85; P<0.005] on *heroin* infusions obtained. The Tukey post-hoc test of the marginal means for dose did not confirm significant differences between any dosing conditions. However, the Tukey test limited to all orthogonal comparisons confirmed significant differences between the sexes at the 0 and 0.0075 mg/kg/infusion doses as well as between the 0.12 and each of the 0.0075 and 0.03 mg/kg/infusion doses within the female group.

The contrast of the within-session patterns by 5 min interval for the lowest and highest doses of oxycodone and heroin with their respective vehicle sessions illustrates distinct patterns within session for the female rats (**Figure 5**). Although a similar pattern was observed for the males, their relatively limited responding precludes a clear interpretation. The ANOVAs confirmed significant effects on infusions obtained in each five minute bin for the females in the oxycodone [Time Bin F (3.599, 21.59) = 4.70; P<0.01, Dose: F (1.038, 6.226) = 24.28; P<0.005, Interaction: n.s.] and heroin [Time Bin F (4.062, 20.31) = 7.33; P<0.001, Dose: F (1.140, 5.700) = 15.20; P<0.01, Interaction: n.s.] comparisons. In contrast there were only significant effects of Time Bin confirmed in the males for the heroin [F (2.580, 12.90) = 4.97; P<0.05] comparison.

**Figure 5.**
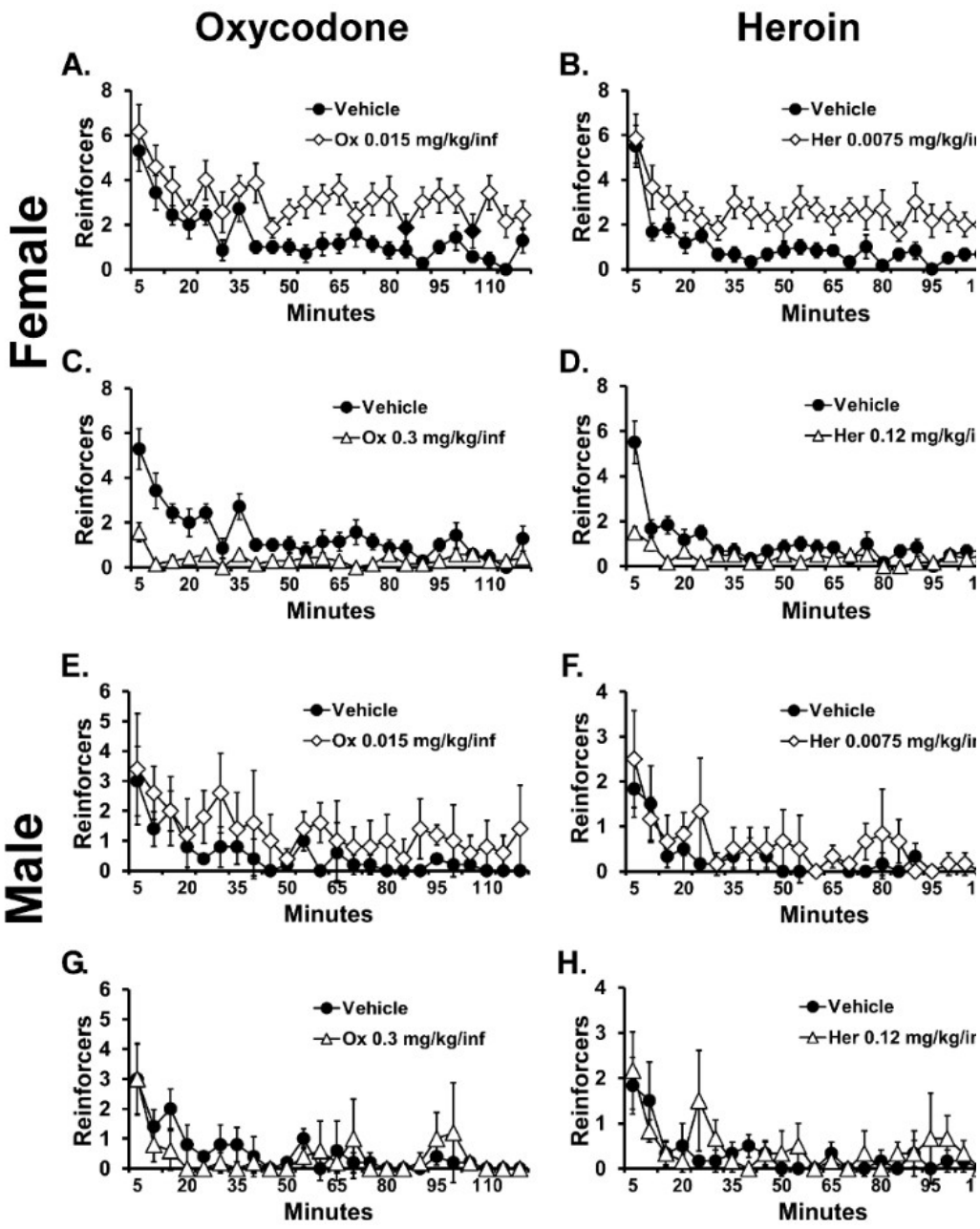
Mean (±SEM) reinforcers acquired in five minute intervals within a 2 h session during the FR1 dose substitutions for female rats self-administering A,B,E,F) low and C,D,G,H) high doses of A,C,E,G) oxycodone and B,D,F,H) heroin contrasted with their respective saline day. Panels F and H are rescaled relative to Panels E and G for visual clarity.

### Progressive Ratio Dose Substitution

Across sex, the rats earned more reinforcers and made more responses in the oxycodone and heroin conditions, and reached higher breakpoints in the heroin condition, compared with vehicle (**Figure 6**). The female rats also obtained more reinforcers. The ANOVA confirmed significant effects of drug condition on reinforcers obtained [F (1.377, 11.01) = 7.65; P<0.05], breakpoint [F (1.498, 11.99) = 8.33; P<0.01] and total correct responses [F (1.219, 9.750) = 10.51; P<0.01]. There was also a significant effect of sex confirmed for reinforcers obtained [F (1, 8) = 5.73; P<0.05]. The Tukey post-hoc test of the marginal means confirmed that saline differed from heroin (reinforcers, breakpoint, total correct responses) and from oxycodone (reinforcers, total correct responses) and the Tukey post-hoc test of all orthogonal comparisons confirmed a significant sex difference for reinforcers obtained in the vehicle and oxycodone conditions.

**Figure 6.**
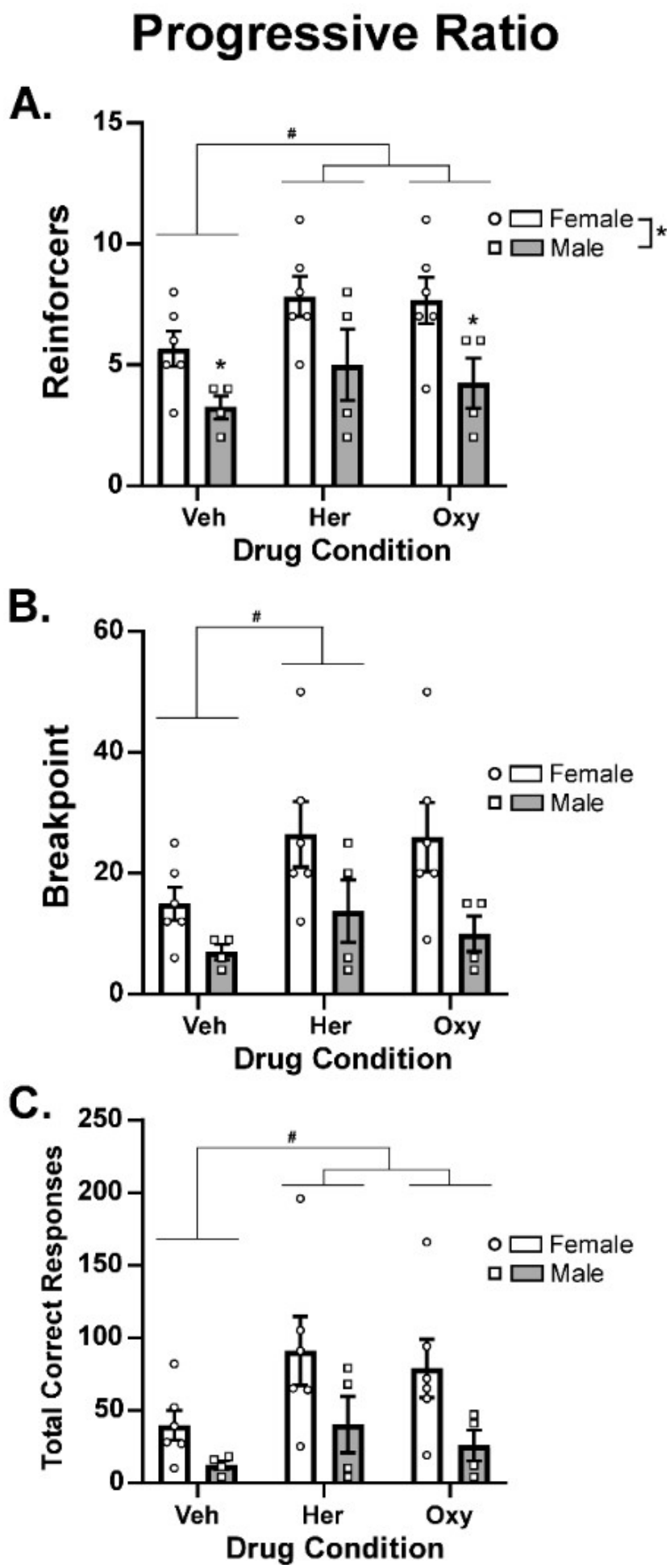
Mean (±SEM; female N=6, male N=4) and individual A) reinforcers delivered, B) final completed ratio (breakpoint) and C) total responses on the drug-associated lever for Vehicle, Heroin (0.12 mg/kg) or Oxycodone (0.3 mg/kg) under a PR contingency.

## Discussion

The study shows, first, that male and female Wistar rats’ intravenous self-administration (IVSA) of oxycodone (0.15 mg/kg/infusion) in 8 h sessions did not differ during acquisition. This was the case for total session intake as well as the amount self-administered in the first two hours or in the initial 5-minute loading phase. This shows the consistency of the absence of a sex difference in acquisition across key intervals of the session. Furthermore, a lack of sex differences observed in the proportion of responses directed at the drug-associated lever during acquisition suggests there were no major differences in learning to pair response with reward. This is dissimilar to our previous finding that female Wistar rats self-administered more infusions of oxycodone (0.15 mg/kg/infusion) in 8 h sessions than did male rats during acquisition (Nguyen et al., 2020) but similar to our finding that male and female Wistar rats self-administered oxycodone (0.15 mg/kg/infusion) in six h sessions at roughly similar rates during acquisition (Nguyen et al., 2024). One potential contributor to the difference is that the former study evaluated adult animals exposed to repeated vapor inhalation (vehicle versus delta-9-tetrahydrocannabinol; THC) during adolescence and the latter groups injected with vehicle or THC prior to IVSA sessions. There was no effect of THC condition in either study, however, so the major difference is the age of arrival in the laboratory.

In prior studies, female Wistar and Heterogenous Stock rats obtained more infusions of oxycodone during IVSA acquisition in 12 h sessions (Foroutani et al., 2026; Kimbrough et al., 2020) and self-administered more oral oxycodone in 1 h sessions (Fulenwider et al., 2020), but Sprague Dawley rats did not differ by sex in oxycodone IVSA in 1 h sessions (Mavrikaki et al., 2017). Female Long-Evans rats consumed a higher oral dose of oxycodone in one (Zanni et al., 2020), but not another study (Corbett et al., 2026), and did not IVSA more oxycodone in 6 h per day access (Samson et al., 2022; Wunsch et al., 2026). Two studies of 8 h IVSA from the same laboratory alternately reported Wistar females with greater intake or no sex difference (Illenberger et al., 2023a; Illenberger et al., 2023b). Furthermore, there were no sex differences within ACI/EurMcwi and M520/N rat strains in 2 h oxycodone (0.15 mg/kg/infusion) IVSA sessions or in a subsequent escalation to 12 h session (Duffy et al., 2026) and a lack of consistent sex differences in a seven rat strain comparison of 2 h oxycodone (0.15 mg/kg/infusion) IVSA (Hodges et al., 2026). No sex difference was reported in 3 or 6 h oxycodone IVSA in Sprague-Dawley rats (Blount et al., 2026; Dick et al., 2026; Richardson et al., 2026) using a training dose (0.10 mg/kg/infusion) lower than the more typical 0.15 mg/kg/infusion.

In contrast with acquisition phase, female rats in this study obtained significantly more infusions of oxycodone and heroin than the male rats during the Fixed-Ratio dose-substitution experiments in the Progressive Ratio experiment. The fact that females differed from males in the FR dose-substitution most dramatically at the lower per-infusion doses is reminiscent of a prior study in which sex differences in methamphetamine IVSA were observed only after lowering the training dose from 0.05 at 0.025 mg/kg/infusion (Gutierrez et al., 2025). Although the FR dose-substitution outcome suggests a low training dose would more reliably produce sex differences in opioid IVSA, a sex difference was only observed later in acquisition of heroin IVSA (Taffe, M. A. et al., 2026b) at a low training dose (0.02 mg/kg/infusion), compared to a more immediate difference observed for heroin at a more typical dose (0.060 mg/kg/infusion) in young and middle aged rats (Taffe, M. A. et al., 2026a). In addition, no sex difference was observed in Long Evans rats trained on oxycodone IVSA at an unusually low training dose of 0.03 mg/kg/infusion (Corley et al., 2026), or in Heterogenous Stock rats trained on heroin (0.02 mg/kg/infusion) IVSA (Rakowski et al., 2025) but with prior food or water training, respectively, on the operant procedure. There was also a lack of sex difference in Sprague Dawley rats trained on oxycodone IVSA at 0.10 mg/kg/infusion (Blount et al., 2026; Dick et al., 2026; Richardson et al., 2026). In total this suggests it is not valid to assume the lowest effective doses identified in a post-acquisition dose-substitution would be more likely to produce a sex difference as a training dose. If there is a maximally sex-discriminative training dose, it may be specific to a give drug class, a specific member of that class and/or other procedural variants.

Although some prior findings which report no sex difference in IVSA when rats are trained in the light (inactive) phase of the light cycle suggest a role for this methodological factor (Mavrikaki et al., 2017; Richardson et al., 2026; Wunsch et al., 2026), there is considerable variation in whether or not sex differences were obtained in models which train rats in the active (dark) period (Blount et al., 2026; Dick et al., 2026; Duffy et al., 2026; Foroutani et al., 2026; Fulenwider et al., 2020; Hodges et al., 2026; Illenberger et al., 2023b; Illenberger et al., 2023c; Kimbrough et al., 2020; Nguyen et al., 2020; Nguyen et al., 2021; Samson et al., 2022). Thus, this does not appear to be a consistent determinant of sex-differences in opioid IVSA.

Although the number of infusions of the lowest doses of oxycodone and heroin differed between sexes, the pattern of intake by five-minute bin (Figure 5) was qualitatively similar. That is, both sexes exhibited a loading phase in the first 5-10 minutes followed by intermittent responses throughout the entire two-hour session. When the highest dose was available, the loading phase was followed by minimal responding in a given five-minute interval on a group mean basis, although each individual respond for additional infusions across the entire two-hour session. The high and low dose patterns for the female rats differed most obviously from the saline responding, which defines the pattern of drug seeking in the absence of reward delivery on the first two times this was experienced. In the comparison with the high per-infusion dose conditions this emphasizes that evidence of drug reinforcement in self-administration can be provided by overall session rates of responding that are lower than produced by the vehicle. In some cases, this may depend on session length, as can be observed in the first 35 minutes of the oxycodone (0.30 mg/kg/infusion) condition for the male rats.

Interestingly, the pattern of high-dose responding may partially address a translational limitation of typical IVSA models of opioid use in studying the propensity for animals to take many infusions over the course of 1-2 hours. In contrast, many humans who inject or inhale drugs select a single administration of a relatively high target dose at relatively low daily frequency (Eger et al., 2026; Wenger et al., 2014); in one study 35% of opioid users exhibited a high frequency use defined as 90 times in the past 30 days (Lambdin et al., 2019). Here we contrast a relatively consistent pattern of infusions every ∼5 minutes when the dose is very low with the initial loading dose in the first five minutes followed by an absence of responding over the following intervals when the dose is high. Although it may be challenging to train IVSA with relatively few high-dose rewards delivered per session, it may be possible to incorporate such designs after initial acquisition.

Physiological responses to non-contingent administration of oxycodone on nociceptive and thermoregulation assays showed a sex difference in this study, with males more sensitive to both anti-nociceptive and hyperthermic responses on initial assessment prior to IVSA. This was observed within an acute bolus dose range (1-5 mg/kg) that was similar to that which was later self-administered over 2 or more hours. For example, mean cumulative oxycodone IVSA in the 0.3 mg/kg/infusion condition of the FR was 2.7 mg/kg for the females and 2.9 mg/kg for the males with individual maximums of 4.2 mg/kg (female) and 4.5 mg/kg (male). This is consistent with a modestly more sensitive male antinociceptive response to heroin (0.5, 1.0 mg/kg, s.c.) in one study (Gutierrez et al., 2022a) but inconsistent with a modestly more consistent response of female rats to inhaled heroin or heroin (0.5 mg/kg, s.c.) in other work (Gutierrez et al., 2021; Gutierrez et al., 2022b). A review of sex comparison in multiple strains found female Sprague-Dawley rats of several sources less sensitive than males to morphine analgesia, perhaps because females were more sensitive to nociceptive stimuli under baseline conditions (Mogil et al., 2000). Sex differences assessed in Sprague Dawley rats found enhanced sensitivity of female rats to oxycodone analgesia but no difference in methadone-induced antinociception (Holtman and Wala, 2006, 2007). Although no sex difference was confirmed post-IVSA, the fact only four males remained in the study diminishes the strength of this evidence. Opioids such as morphine, heroin, oxycodone and fentanyl have been shown to increase male rat body temperature at lower doses but decrease temperature at higher doses (Afzal and Kiyatkin, 2019; Bhalla et al., 2011; Geller et al., 1983; Truver et al., 2020); effects on female rats are less well reported. In one comparison, female Sprague Dawley rats were less sensitive to the hyperthermic effects of heroin by inhalation or injection and exhibited more pronounced hypothermia under some dosing conditions (Gutierrez et al., 2021; Gutierrez et al., 2022b). The present finding extends this sex difference in temperature response to oxycodone.

In conclusion, the study found that the acquisition of oxycodone (0.6 mg/kg/infusion) IVSA in 8 h sessions did not differ by sex. Thus, the outcome is inconsistent with prior studies where female rats obtained more opioid infusions (Cicero et al., 2003; Deckers et al., 2025; Klein et al., 1997; Nguyen et al., 2020; Taffe, M.A. et al., 2026; Towers et al., 2022; Townsend et al., 2019), and is consistent with IVSA studies in which no sex differences in opioid intake were observed (Carter et al., 2021; D’Ottavio et al., 2023; Lynch and Carroll, 1999; Mavrikaki et al., 2021; Mavrikaki et al., 2017; Rakowski et al., 2025). Together this evidence cautions against over-generalizing the presence or absence of a sex difference in opioid self-administration and recommends continued inclusion of both sexes in a program of research.

## Contributors

MAT: Conceptualization; Data curation; Formal analysis; Funding acquisition; Methodology; Project administration; Resources; Supervision; Visualization; Roles/Writing - original draft; Writing - review & editing. YG: Investigation; Methodology; Writing - review & editing. Both authors reviewed the manuscript.

## Acknowledgements

The authors are grateful to Helen S. Kim, Veronika E. Espinoza, Sophia A. Vandewater, Sydney L. Mehl and Ryan Park for technical assistance.

